# Resource-mediated ecological structures and robustness: what makes a community richer does not make it stronger

**DOI:** 10.64898/2026.12.18.775119

**Authors:** Massimo Amicone, Aitana Ralda Corfas, Clément Vulin, Sara Mitri

## Abstract

From the human gut to the soil, strong environmental changes can cause permanent shifts in microbial community composition through species extinction, often reducing ecosystem health. Yet, the community properties that favor or limit species loss upon disturbance remain poorly understood. Theoretical studies often focus on direct species-species interaction networks and analyze their asymptotic stability—the ability of a community to recover from minor perturbations on species abundances. These phenomenological approaches ignore the explicit mechanisms behind both species interactions and disturbances, making it difficult to predict the fate of a microbial ecosystem facing strong and prolonged environmental changes. Here, we simulate the dynamics of species-rich ecosystems with different resource consumption strategies, cross-feeding networks and environmental resource supplies, and compare the propensity to lose species across these different ecological structures. Modeling interactions through explicit metabolite exchanges and disturbances through environmental parameters, we identify a trade-off between community richness and robustness: The same ecological structures that favor species richness—resource specialization, non-nested cross-feeding, and resource richness—exacerbate species loss upon disturbance. This richness-robustness trade-off changed whether we considered absolute or relative species loss, and whether the disturbance affected the species’ growth rates or the resources. Mapping our resource-explicit framework into species-species interactions further revealed that the interaction networks alone could not explain the variation in community robustness. We argue that a mechanistic understanding of interactions is essential to fully capture the community dynamics. Our work provides an explicit link between ecological structures, richness and community robustness, advancing our understanding of how microbial ecosystems can respond to future environmental challenges like antibiotic treatments and temperature increase.

## 1 Introduction

Microbial communities govern global biochemical cycles and contribute to the health of every ecosystem on Earth. Their activity and functions depend on composition, on the interactions among its members and on the environment they are living in. Over the last two decades, advances in sequencing technologies have generated immense data sets describing the composition of natural microbiomes around the globe. Yet, our ability to link genetic composition to functional units and environmental factors remains limited and we still lack general principles to explain how such diverse ecosystems assemble, function and respond to environmental changes. On the other hand, theoretical studies provide general principles, but are often too abstract or simplistic to help predict the fate of natural microbiomes.

Most of our understanding of community ecology comes from mathematical models describing direct species-species interactions and the ensuing dynamics known as the generalized Lotka-Volterra (gLV) framework. A key strength of the gLV framework is its mathematical tractability and the ease of computing asymptotic stability, the property of a community to go back to its original composition after a small perturbation on the species abundances. Analysing the stability of complex dynamical systems through random matrix theory, the seminal work by Robert May challenged the scientific community with an apparent paradox: communities with many interacting species should be unstable [1], and yet we observe many species-rich communities in nature [2, 3]. Subsequent studies on complex community dynamics demonstrated how species-rich ecosystems can be stabilized by specific structures in the interaction network [4, 5, 6], for example by reducing the fraction of cooperative links [7] or by reducing competition between successful species [8].

While asymptotic stability helps explain how complex communities can persist in relatively constant environments with small fluctuations in their species abundances, it does not inform us about the fate of a community facing long periods of unfavorable conditions, which can change species traits and cause extinctions. For example, healthy gut microbiomes are often considered stable as their composition (at the species or higher taxonomic levels) remains relatively conserved over time [9, 10]. But, continuous antibiotic treatments or diet shifts can lead the gut microbiome towards new stable states [11, 12]. Such dysbiotic states are commonly associated with reduced health, not only in the gut but also in environmental microbiomes such as the soil [13, 14]. But, the composition and diversity of new stable states cannot be inferred from linear stability analyses and the ecological factors favoring or preventing dysbiosis remain poorly understood. Deciphering the link between a community’s properties and its response to different environmental challenges is key to predicting the fate of microbiomes facing strong and prolonged perturbations, such as antibiotic treatments or diet shifts. Here we ask: what makes a community more or less robust to species loss when exposed to prolonged environmental challenges?

To answer this question, we generated communities whose members interact with one another in different ways and compared their propensity to lose species when subjected to environmental changes. Contrary to classical stability analyses, we characterized the composition and diversity of the new steady states achieved after strong and prolonged perturbations (i.e. press disturbances).

Another simplifying assumption of gLV models is that interactions between species are constant and independent of the environment they are in. Microbial interactions are, however, often mediated by metabolites, thus time-[15] and context-dependent [16, 17, 18]. Both theory and experiments suggest that to fully explain community ecology we need to understand the metabolite-driven interactions taking place between microorganisms and their environment [19, 20]. For this reason, we modeled consumer-resource dynamics whereby species-species interactions and the resulting ecological structures depend on shared metabolites [21], all of which can act as food sources (thus referred to as resources). In particular, we generated different scenarios that we call “ecological structures” by simulating communities with different consumption strategies (e.g. specialist vs generalists species), resources with different stoichiometric properties (e.g. trophic vs random transformation), and providing different numbers of resource types (e.g. poor vs rich environments) (Fig. **1**B).

**Fig. 1:**
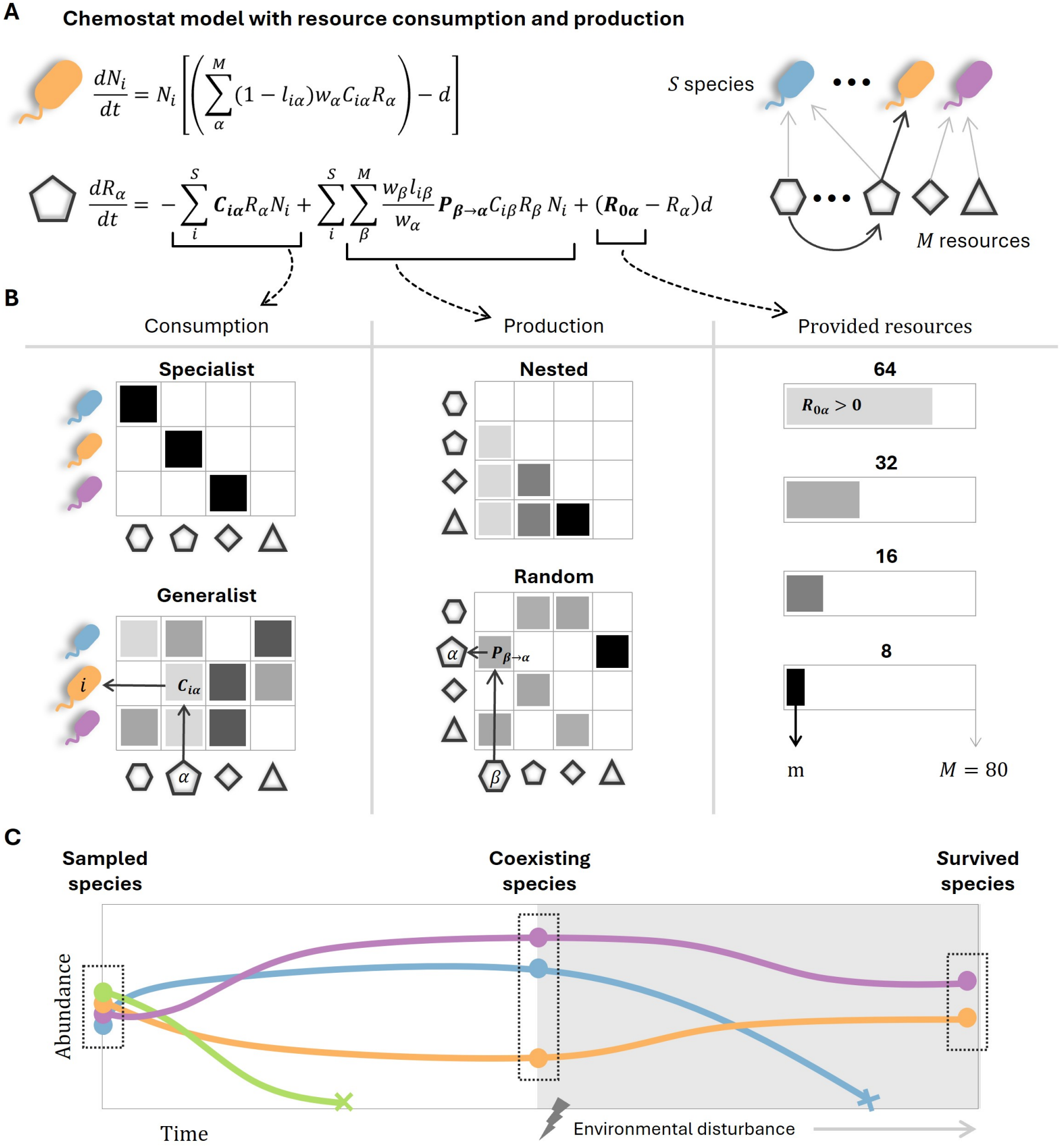
Model and ecological structure definitions. **A)** System of Ordinary Differential Equations (ODEs) describing *S* species and *M* resources. Upon uptake, resources are transformed in part into biomass (growth) and the remaining part into other resources. **B)** Ecological structures under study. Through the sparsity of the consumption matrix (*C*) we control the degree of specialization. Through the distribution of the stoichiometric matrix (*P*) we control the degree of nestedness (i.e. trophic organization of resources). Through the environmental input (*R*_*0*_) we control the number of provided resources. The shade of gray represents the magnitude of the corresponding parameter: darker grays indicate respectively, larger consumption rates, larger transformation proportions and larger resource concentrations. **C)** Illustration of the simulated dynamics: After sampling *S* species with a given underlying structure, we wait until steady state to count the coexisting species, then apply a specific disturbance until a new steady state is reached and quantify again the surviving species.

We found that the same ecological structures favoring species richness (specialization, non-trophic resources, cross-feeding and environmental richness) hinder robustness to disturbance, measured as the propensity to limit species extinctions. However, such a richness-robustness trade-off changes whether we consider absolute or relative species loss, and whether the disturbance affects the species’ growth rates or the resources. Finally, we showed how species-species interaction metrics alone can describe community richness, but are not enough to recapitulate the observed variation in community robustness, demonstrating that a metabolite-driven understanding of the ecological structure helps explain the fate of microbial communities facing environmental disturbances.

## 2 Results

To study how the ecological structure of a microbial community can affect its species composition and robustness, we modeled species growth under resource consumption and production, and compared ecosystems with different degrees of competition and facilitation via cross-feeding. A set of Ordinary Differential Equations (ODEs) describes the dynamics of *S* species and *M* resource types in an open system (e.g. a chemostat subjected to constant inflow of resources and outflow of both resources and organisms) (Fig. **1**A). Each resource *α* is consumed according to the species metabolic profiles (here encoded by the consumption matrix *C*), but can also be produced as a byproduct of resource transformation (here encoded by the stoichiometric matrix *P*) (model details in *Materials and Methods*).

We focused on three ecological structures defined at the species, resource, or environment levels (Fig. **1**B). On the species level we varied the degrees of resource specialization: specialist, intermediate or generalist communities are assembled from species that consume on average ~ 1, 15 or 50% of all possible resource types, respectively. We also assembled mixed communities by sampling both specialist and generalist species. On the resource level we varied their trophic organization: resource production is either random (where every resource can be transformed into any other), nested (where complex resources can be transformed into simpler ones, but not the other way around), or absent (where all consumed resources are converted into biomass). Finally, we varied the environmental input by providing only a subset of resources (*m* = 8, 16, 32 or 64) out of a fixed total (here *M* = 80). To control for biomass, when varying the number of provided resource types, we kept the total carbon amount constant (here 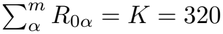).

Through a full factorial exploration of these structures we compared communities across 48 conditions, with a number of sampled species ranging from 10 to 300, simulating 20 replicates each (for a total of 16320 communities).

### Resource richness, non-nested cross-feeding and specialization favor species richness

First, we analyzed how the ecological structures influence the number of coexisting species prior to any disturbance (Fig. **1**C). For each simulated ecosystem, we considered all species with density below 10^−*6*^ to be extinct (this means that a unit of biomass can be thought of equivalent to 10^*6*^ cells). Once a community had approached steady state, we counted the number of coexisting species and compared the final richness across ecological structures (Fig. **2**, *Materials and Methods*).

**Fig. 2:**
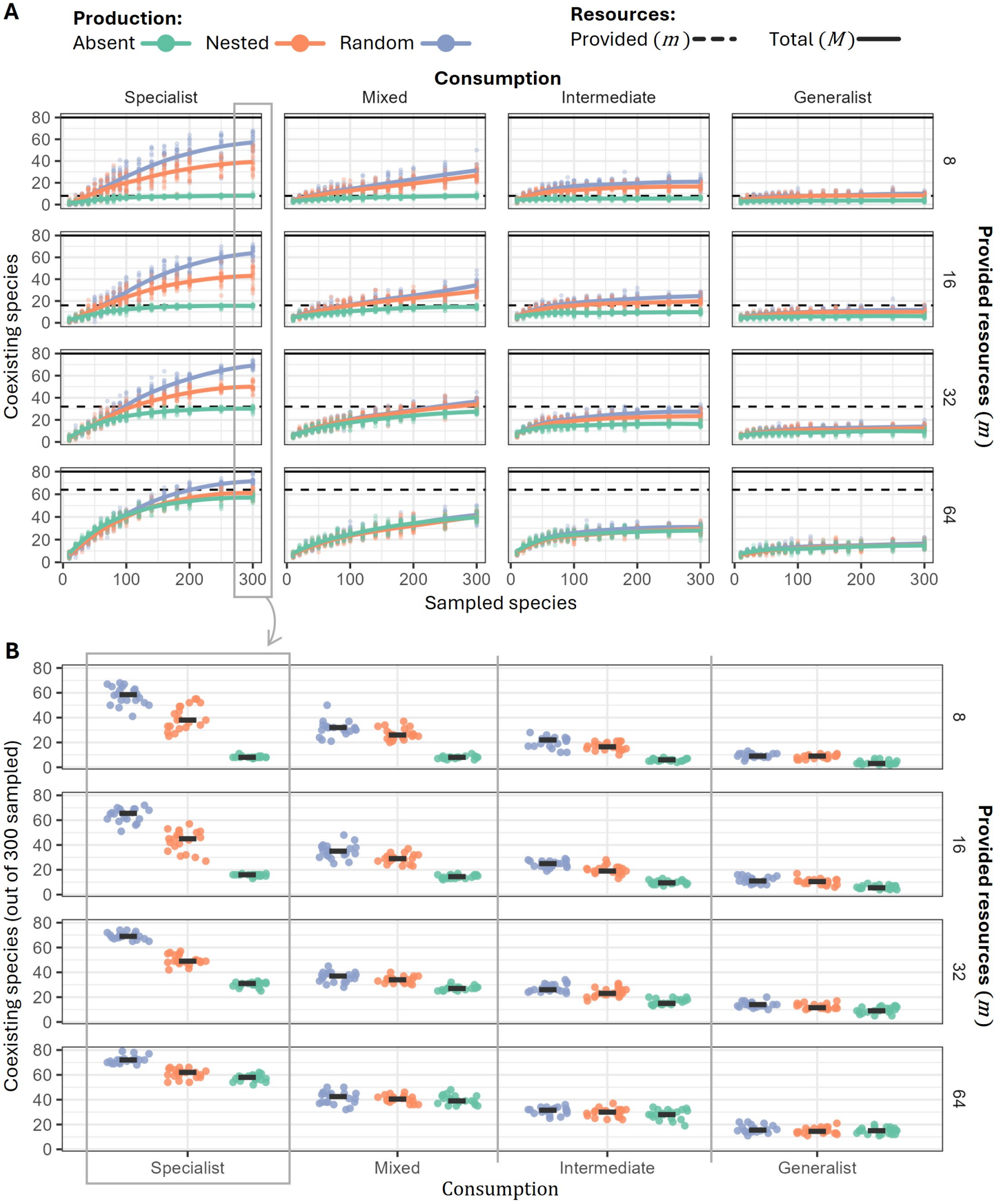
Ecological structures shape richness prior to disturbance. **A)** Number of coexisting species at steady state without any disturbance, organized by production type (colors), consumption type (columns) and number of provided resources (rows). Richness increases going from right to left and from top to bottom, both within and between panels. Individual dots correspond to independent communities, while the continuous colored lines represent their smoothed average. Dashed and solid black lines represent respectively the limits imposed by the provided and the total resources. **B)** Subset of data showed in panel A, for communities obtained at the largest sampling effort (*S* = 300). Black segments represent the median of the data points.

By increasing the sampling size, we can access communities where more species coexist until richness saturates (Fig. **2**A). As expected by the competitive exclusion principle [22], the number of coexisting species is limited by the available resources: When resource production is absent (i.e. without cross-feeding), richness is bound by the number of externally provided resources (*m*), but with cross-feeding, richness can increase up to the number of all possible resources (*M*, Fig. **2**A). Taken together, the sampling size, the number of provided resources, specialization and cross-feeding had a positive impact on richness (*p-value* < 10^−6^ after multiple linear regression analysis). These results follow community-ecology expectations [23], in fact more resource types and cross-feeding can increase the number of niches and specialization should reduce niche overlap, all in favor of coexistence (Fig. **2**B). Perhaps more unexpected, among the communities with cross-feeding, nested resource production resulted in poorer communities compared to random production (Fig. **2**). This is because in ecosystems with a trophic resource organization, if the most complex resource types are not provided externally, they cannot be produced. In support of this explanation, when we forced the provided resources to be the most complex ones (instead of a random subset) the final richness is equal to the random production case (Fig. S1).

Communities that were assembled from a mix of specialist and generalist species had more coexisting species compared to communities with intermediate specialization. This is because the environment filtered out most of the generalist species and these communities ended up resembling the specialist ones (Fig. S2).

### The ecological structures that favor richness exacerbate species loss upon disturbance

Next, we characterized how these communities respond to disturbances of different types and strengths. To study the effects of ecological structure on robustness, we took the previously obtained communities, applied prolonged disturbances with different intensities and measured the number of species present at the new steady state (Fig. **1**C). We started by simulating disturbance as an increase in the dilution rate, and we later compared community responses across additional disturbance types.

Increasing disturbance intensity (i.e. dilution rate) causes species extinctions, but the propensity to lose species varies across ecological structures (Fig. **3**). Measuring robustness through the rate at which species are initially lost (per unit of disturbance increase, Fig. **3**A), our simulations showed that the number of provided resources, specialization and cross-feeding have a negative impact on robustness (*p-value <* 10^−6^ after multiple linear regression analyses). The same properties that favored richness make the communities less robust to dilution increase (Fig. **3**B). Such an inverse relationship between what favors richness and robustness was true also for the resource production structure: while communities without cross-feeding or with nested production maintain fewer species compared to communities with random production (Fig. **2**B), these tend to be more robust (Fig. **3**). When species rely on cross-fed resources, one might expect a cascade of extinctions following the loss of producers. This can explain the observed non-linear richness decay (as shown in Fig. **3**A) and why communities without cross-feeding are the most robust.

**Fig. 3:**
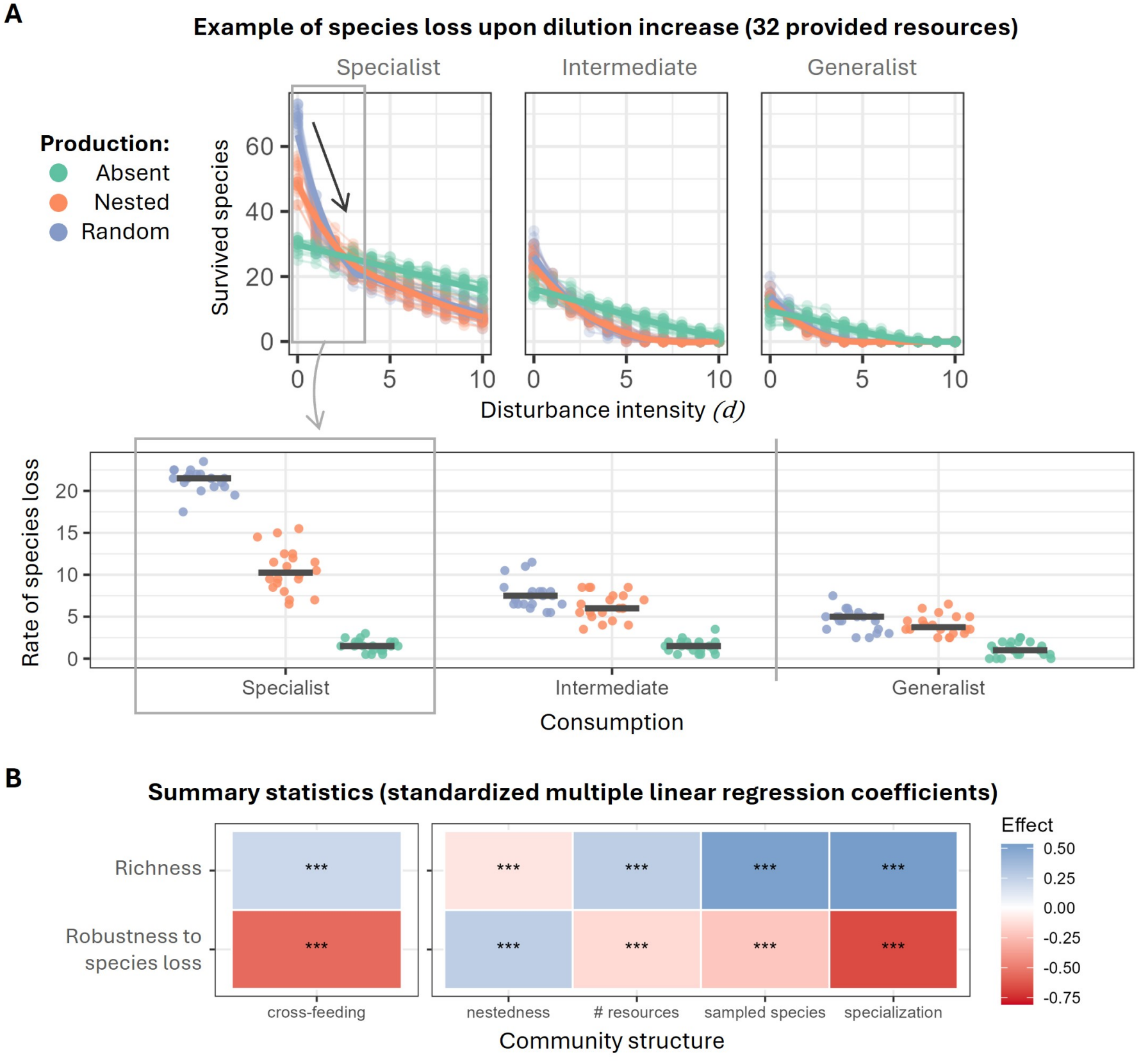
Ecological structures shape robustness to species loss. **A-B)** Example of species loss upon disturbance for communities assembled in an environment with 32 provided resources (full dataset shown in Fig. S3). The top plot shows the number of surviving species for increasing disturbance intensity. Here, individual dots and thin lines correspond to independent communities, while the thick colored lines represent their group-specific smoothed average. The bottom plot shows the corresponding rate of species loss, measured as the slope along the first three disturbance intensities, per replicate. Here, solid black lines represent the median of the data points. Data is organized by production type (colors) and consumption type (columns). Species loss increases going from right to left, both within and between panels. **B)** Standardized multiple linear regression coefficients (“Effect” represented by color) whereby the independent variables are nestedness, provided resources, sample size, specialization and cross-feeding, and the dependent variables are richness or robustness to species loss. Cross-feeding is separated from the rest because its effects were tested independently (see Materials and Methods). The 3 asterisks indicate p-values *<* 10^−3^.

### Structure-robustness relationships vary between absolute and relative species loss

In our simulations, communities starting off with a higher number of stable species tend to lose them more easily upon disturbance, regardless of the underlying ecological structures (Fig. **4**A). To account for the variation in the starting number of species, we recalculated robustness through the rate of species loss, but this time relative to the initial community richness (Fig. **4**B). While some of the ecological structure effects did not vary between the absolute and relative definitions of robustness, others changed sign (Fig. **4**C). For example, while generalist communities lost fewer species compared to specialist ones (Fig. **3**A), these made up a larger fraction of the initial richness (Fig. **4**B, right). Thus, quantifying the rate of relative species loss, generalist communities are the least robust, opposite to what we concluded based on absolute species loss (Fig. **4**B-C, S3). On the contrary, the initial richness did not change our conclusions on the effect of cross-feeding and trophic resource production: quantifying robustness through relative species loss, communities with random production are the least robust, followed by nested production and communities without any production (Fig. **4**B-C, S3).

**Fig. 4:**
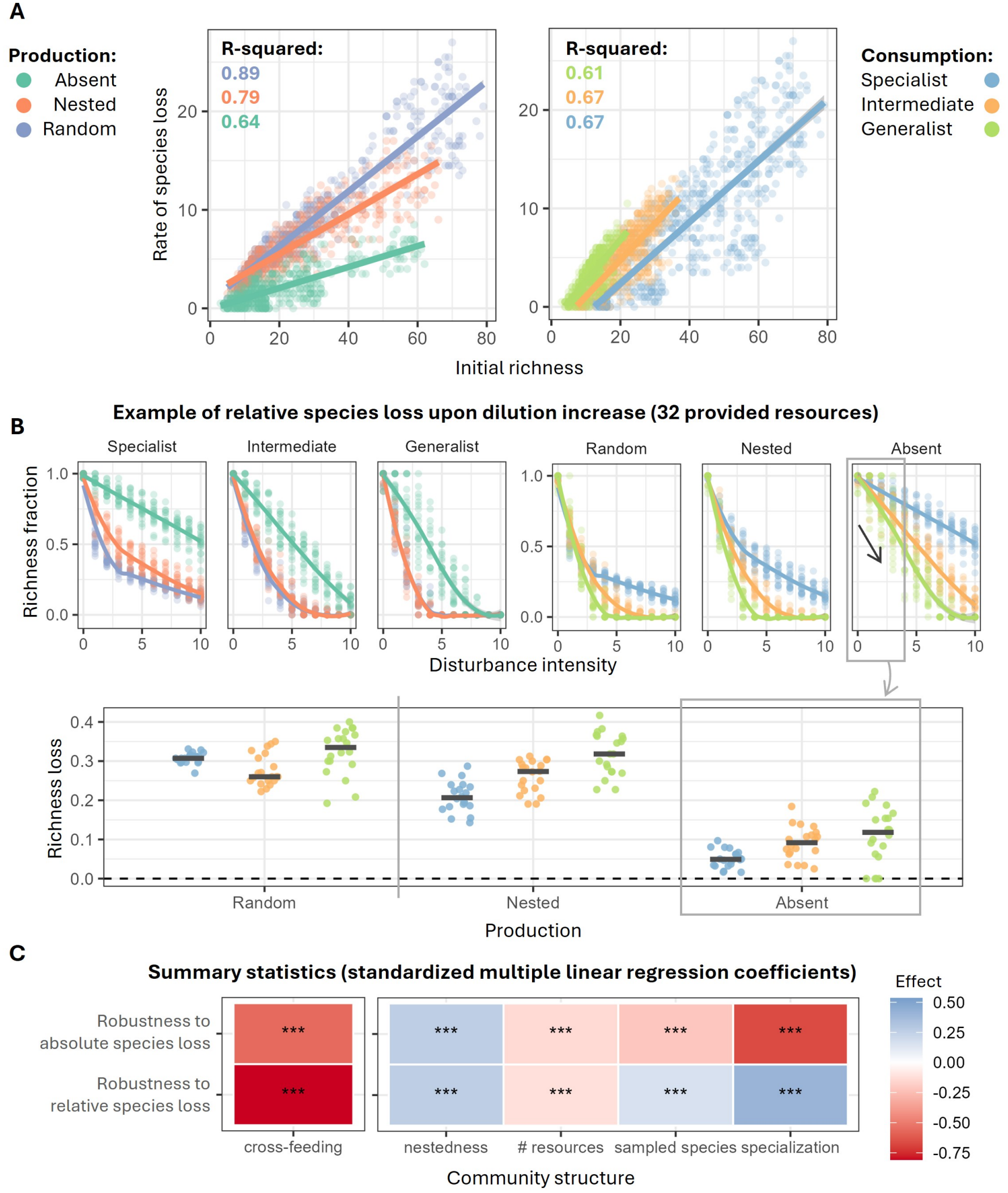
Richness bias and relative species loss. **A)** Species loss correlates with initial richness across both production and consumption types. Individual dots correspond to independent communities, while the continuous colored lines represent their group-specific linear regressions. The two panels show the same data, but organized based on their production or consumption types. **B)** Example of richness loss upon disturbance for communities assembled in an environment with 32 provided resources (full dataset shown in Fig. S3). The top plot shows the fraction of richness maintained when increasing disturbance intensity. Here, individual dots and thin lines correspond to independent communities, while the thick colored lines represent their group-specific smoothed average. The bottom plot shows the corresponding rate of richness loss, measured as the slope along the first three disturbance intensities, per replicate. Here, solid black lines represent the median of the data points, and the data is organized by consumption type (colors) and production type (columns). **C)** Standardized multiple linear regression coefficients (“Effect” represented by color) whereby the independent variables are nestedness, provided resources, sample size, specialization and cross-feeding, and the dependent variables are robustness to either absolute or relative species loss. Cross-feeding is separated from the rest because its effects were tested independently (see Materials and Methods). The 3 asterisks indicate p-values *<* 10^−3^.

In summary, the community variables with positive effects on richness (sampling size, resource input, cross-feeding and specialization) have a negative impact on robustness to absolute species loss, and vice versa (Fig. **3**B). This suggests a trade-off between how many species a community can support and how many can resist disturbances. However, when controlling for initial richness and focusing on relative species loss, specialization did not show this trade-off, but had a positive effect on both richness and robustness (Fig. **4** and Fig. S3), suggesting that overall specialist communities remain richer even after disturbances. An alternative definition of robustness (*R*50), which quantifies the amount of disturbance needed to lose at least 50% of the initial richness (see *Materials and Methods*) correlates with the rate of relative species loss, confirming that specialization and nestedness have an overall positive effect on robustness, while the presence of cross-feeding makes communities less robust (Fig. S4).

### Robustness to disturbance depends on disturbance type

So far we have discussed disturbance driven by an increase in the dilution rate. Next, we asked whether the community robustness observed for such a disturbance can be generalized also for other disturbance types. We found a significant correlation between robustness to dilution increase and robustness to antibiotic-like disturbances (Fig. S5, p-value <10^−6^), which results in similar structure-dependent responses (Fig. S6). This is because we defined the antibiotic-like disturbance in a similar way to the dilution disturbance: by adding a death term on the species dynamics (see *Materials and Methods*). Contrary to dilution however, the antibiotic-like disturbance does not affect the resource dynamics suggesting that (at least in our system) species loss is driven by insufficient growth more than by resource outflow.

Instead, robustness to resource removal did not correlate with robustness to dilution (Fig. S5, p-value≃ 0.5). When disturbing the ecosystems through resource removal, the communities responded overall similarly across conditions (Fig. S7). However, the simulated ecological structures still had significant effects on robustness: These were in the same direction as for the other disturbance types, except for cross-feeding, which significantly (but weakly) increased robustness to relative species loss (Fig. S6, p-value*<* 10^−3^).

These results demonstrate that the effects of ecological structure cannot be generalized to any disturbance, but characterizing disturbance types based on their mode of action could help improve predictions of community response across different environments.

### Pairwise interactions can capture variation in richness but not robustness

Finally, we asked whether species-species interactions alone could recapitulate the observed richness and robustness patterns, without knowing the mechanisms underlying such interactions (i.e. being agnostic to the resource-mediated ecological structures). Following recent theoretical advances [15, 24], for each community we mapped the resource-driven interactions into Lotka-Volterra species-species interactions (see *Materials and Methods*) and linked the resulting distributions with our observations on richness and robustness (Fig. **5**A).

**Fig. 5:**
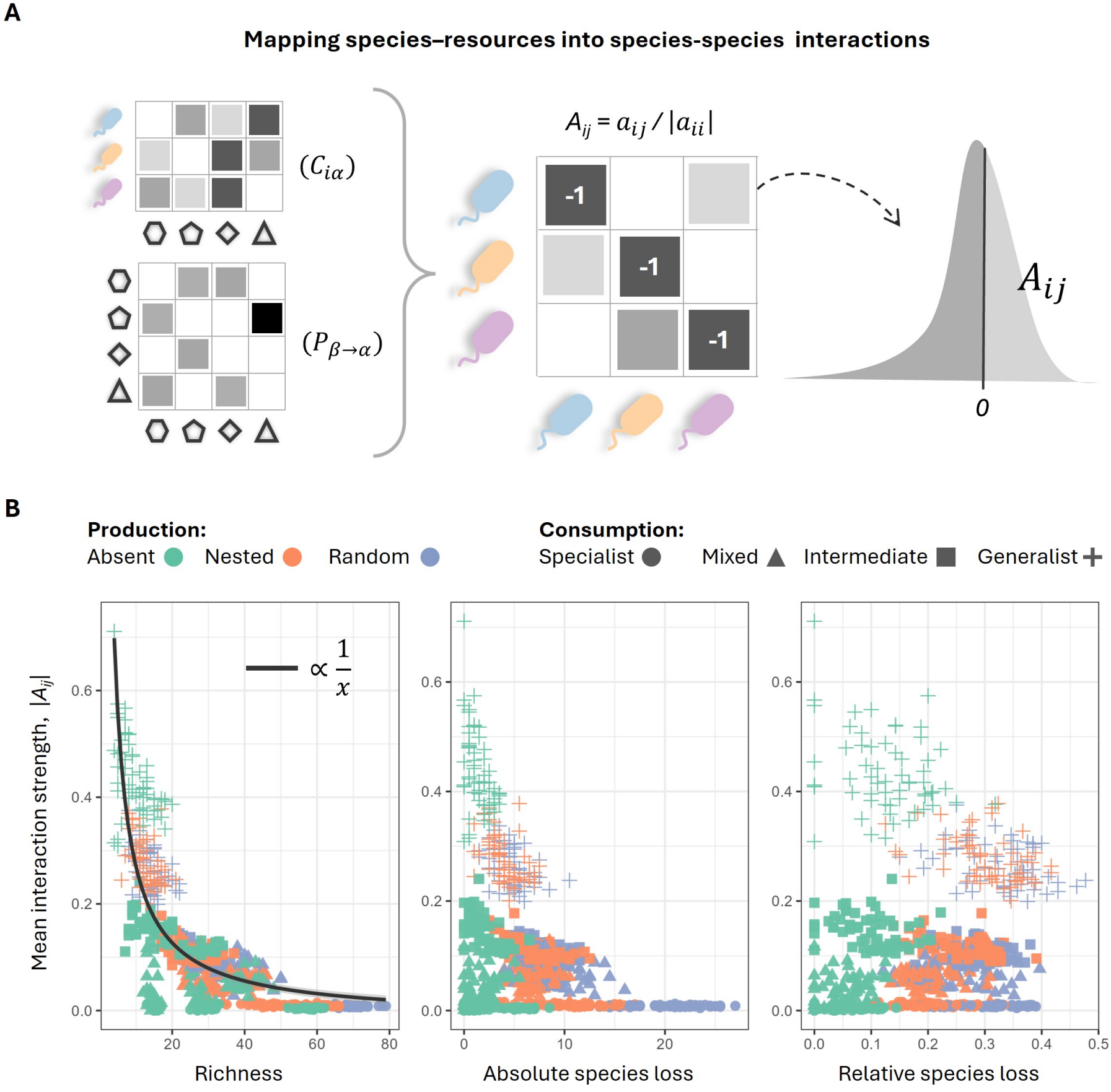
Species-species interactions can explain community richness but not robustness. **A)** Illustration of how we map our species-resource interactions to species-species interactions. For each community we obtain a matrix of pairwise interactions, we normalize by the diagonal elements (i.e. by the intra-specific interactions *a*_*ii*_) and calculate summary statistics of the resulting distribution. **B)** Relation between the mean interaction strength (|*A*_*ij*_|) and community richness or robustness computed as absolute and relative species loss. Each symbol represents a simulated community, while the black line represents a fit through reciprocal function. The relationship with the fraction of positive interactions is shown in Fig. S9.

As expected, generalist species engage in stronger competition, but cross-feeding can reduce it and increase the fraction of positive interactions. These positive interactions appear to be strong but few in generalist communities, while weak and many in specialist ones (Fig. S8). We also found that the richest communities are characterized by weak interactions (Fig. **5**B, left) and by many but weak positive ones (Fig. S9). This reflects the fact that more species can coexist when cross-feeding increases the number of niches and the diversified metabolic profiles reduce niche overlap.

Upon disturbance, the communities that lost most species were characterized by weak interactions, many of which positive (Fig. **5**B, center, Fig. S9), in line with the previously described correlation between richness and absolute species loss (Fig. **4**A). While interaction properties could recapitulate the observed variation in richness, they did not capture the variation in relative species loss (Fig. **5**B, right, Fig. S9). Only when taking into account the resource-mediated structures did patterns emerge that could relate interactions to robustness, but these varied depending on the ecological structure of interest. For example, stronger interactions seem to exacerbate relative species loss when comparing across communities with different consumption but equal production strategies, but can have the opposite effect when comparing across communities with different production but equal consumption strategies (Fig. S10). If we were agnostic to the underlying metabolic structures, it would not be possible to link species-species interaction sign and strength with relative measures of robustness. This suggests that mechanistic information behind a given set of interactions is needed to fully characterize how a community will respond to environmental disturbances.

## 3 Discussion

Simulating the dynamics of multi-species communities, we described the relationship between an ecosystem’s ecological structure (i.e. the network of species-resource and resource-resource interactions), its richness, and robustness to species loss upon disturbance.

We found that communities composed of specialist species engaging in cross-feeding interactions are the richest, but also the most susceptible to species loss upon disturbances. Symmetrically, a trophic organization in the resource conversion matrix (i.e. complex metabolites broken down into simpler ones) can sustain poorer but more robust communities, compared to random resource conversion. Altogether we identified a trade-off between the richness that a community can sustain and the rate at which species go extinct upon sustained environmental disturbances. This generates testable hypotheses on how the environment can shape key properties of natural microbial communities, and can provide specific mechanisms to be tested in laboratory settings.

Such a richness-robustness trade-off emerged when measuring robustness through the absolute number of species going extinct. When we focused on species loss relative to the initial richness (i.e. fraction of species loss), richer communities were not necessarily less robust. For example, we showed that while specialist communities lost species more easily than generalist ones, these made up a smaller fraction and allowed specialist communities to sustain stronger disturbances (Fig. **4**). These results highlight how different definitions of community properties might lead to contrasting results. Whether absolute or relative measures of robustness are more appropriate will depend on the specific cases. For example, if one is interested in a function performed by a single, low abundant species, absolute measures of species loss might better characterize the probability of maintaining the function after disturbance. Instead, one might prefer relative measures of robustness if the property of interest is redundant and carried out by multiple species (e.g. richness itself).

Here we focused on robustness to species loss, as opposed to the classically studied asymptotic stability [1, 4, 7, 25], which describes the response of a community to small deviations in their species composition. While such approaches can help explain the conserved composition of microbiomes over periods of relatively favorable environmental conditions, they are less suited to study the fate of communities that suffer a strong disturbance, such as continuous antibiotic treatments, diet shifts or temperature increases. In these cases we might expect species traits, including growth rates, to change and extinctions to occur [26]. Both processes were central to our study, but usually overlooked by linear stability analysis.

Beyond linear stability, several alternative approaches can be used to study the consequences of environmental changes on species coexistence. First, structural stability can be used to identify the regions in the parameter space under which species can stably coexist, thus providing the likelihood of a community persisting through changes in species traits [27, 6, 28]. Second, in graph theory, robustness is defined as the property of a network (i.e. a community) to limit secondary extinctions following the removal of a node (i.e. a species) [29, 30, 31]. While these approaches help clarify the role of network topology and species properties, they ignore the dynamical properties of a community and lack explicit mechanisms driving species extinctions. Structural stability could be applied to resource-mediated dynamics (e.g. [32]). However, we opted here for a simpler simulation-based approach to prioritize interpretability and explicitly link environmental changes to the underlying ecological consequences. Future work could extend our analysis and test whether the observed structure-robustness relationship could be quantified through structural stability.

Our simulated communities each started with a set of randomly sampled species that were initially out of equilibrium, but a subset of which eventually reached a steady state. By definition, the final set of coexisting species form a feasible community, which is also asymptotically stable [28]. Thus, our results on community richness can find parallels with community stability. Consistent with previous findings, we observed that stability in rich communities is achieved through weak interactions [33, 7]. Assuming a threshold after which interactions are negligible, this result can also be interpreted in terms of connectivity, consistently with classical results on the diversity-stability trade-off showing that rich communities need to be poorly connected [4]. In agreement with empirical and theoretical work [34, 35], we observed that resource diversity can stabilize richer communities. However, the same communities were more susceptible to species loss, suggesting a stability-robustness trade-off (Fig. **3**).

Linear stability analyses have led to the conclusion that positive interactions should destabilize rich ecosystems. This result is supported by species-species interaction-based models, such as the generalized Lotka-Volterra framework [7], whereby positive feedback loops between species can lead to unbounded growth, thus unrealistic and unstable dynamics (but see [36]). Contrarily, we observed that stable communities of many species can be enriched with positive interactions (Fig. S9). Consistent with previous studies, when growth is modeled through resource consumption, positive interactions result from metabolic exchanges and can give rise to rich and stable communities [21, 37, 38, 39]. While cross-feeding can favor the assembly of rich and stable communities, we found that it can hinder robustness (regardless of its relative or absolute definition). This stands in contrast to recent theoretical work on microbial cross-feeding networks that found that cooperation increases robustness to ecological disturbance [37]. While many aspects vary between our model and theirs, we argue that the discrepancy mainly comes from what is being compared. In fact, they observed that what enhances robustness to environmental disturbance is increasing the strength of public good production within a previously assembled community (effectively increasing the access to biomass without costs). This is different from generating random communities with different properties and then comparing the consequences of such properties. When they controlled for the fraction of positive interactions through the number of metabolic dependencies (i.e. auxotrophies), they also observed that more positive interactions decrease robustness, in line with our conclusions [37]. In addition, the authors defined robustness as the strength of disturbance needed to cause a first extinction, and it is unclear how the conclusions would vary with different definitions, as we have discussed here.

Because our work is based on numerical simulations, its results cannot be generalized beyond the tested parameter combinations. We simulated dynamics where tens to hundreds of species interact through as many different metabolites. While the number and types of metabolites controlling natural microbiomes can vary across environments, it is likely in the same order of our simulations. For simplicity, we also assumed that a single individual can consume multiple resources simultaneously, and we ignored both regulation and evolution. Future work might investigate how community robustness is shaped by proteome allocation strategies and/or phenotypic and genetic heterogeneity [40].

To conclude, we performed a simulation study to describe how ecological structures within a community’s interaction network can modulate its richness and robustness. By focusing on species loss, rather than stability, our work generates explicit hypotheses and easy-to-interpret readouts to understand an ecosystem’s response to environmental challenges (e.g. in gut dysbioses). And, by focusing on resource-mediated interactions, rather than the more phenomenological species-species interactions, our work provides concrete knobs to manipulate the ecological structure of a community and, ultimately, to design more robust ecosystems.

## 4 Materials and Methods

### Mathematical model of growth by resource consumption and production

We built a mathematical model describing the dynamics of *S* species and *M* resources in an open system with constant inflow and outflow (i.e. a chemostat). We expanded classical consumer-resource models [41] by including cross-feeding and described the ecosystem dynamics via the following set of Ordinary Differential Equations (ODEs):

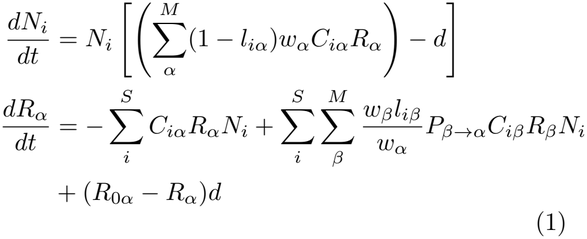

Here, the two sets of equations describe the change in the density of species (*N*_*i*_) and resources (*R*_*α*_) over a short time. Each species *i* grows by taking up resources at rate *C*_*iα*_ and converting a fraction (1 − *l*_*iα*_) into biomass. For simplicity, we assumed the growth rate to be proportional to the resource concentration, instead of Monod-like. The remaining part (*l*_*iα*_) is transformed into other resources according to the stoichiometric matrix *P* and “leaked” into the environment. *w*_*α*_ represents the energetic value (e.g. carbon content) of a unit of resource *α* so that resources with larger values can generate larger biomass. Each resource *α* is consumed with rates *C*_*iα*_ and produced potentially from every other resource *β* and species *i* according to the product *P*_*β*→*α*_*C*_*iβ*_. Energy conservation is ensured by constraining to 1 the sum of the column elements of *P* [21]. This can be thought of as a redistribution of carbon atoms that from one resource type *α* are recycled to produce a second resource type *β*, in amounts that depend on its value *w*_*β*_. If *α* is among the provided resources, then it is freshly supplied at rate *d*. Finally, both species and resources are flushed out with constant rate *d*. This rate governs the timescale of the system and also the growth rate necessary to survive in the environment.

#### Ecological structure definition and parameters choice

We studied three types of ecological structure and simulated all their factorial combinations (Fig. **1**). One ecological structure was defined through the species consumption strategies, which we controlled via the specialization score *s* of the consumption matrix *C*. In particular, for a given *s*, we sampled the species phenotypes according to the following probability: *Prob*(*C*_*ij*_≠ 0) = 1 − *s*(*M* − 1)*/M*. Specialist, intermediate and generalist species have respectively a specialization score equal to 1, 0.8 and 0.5, which following our definition resulted in the consumption of 1, 17, or 40 resources on average, out of the total 80. Mixed communities were instead assembled by merging specialist and generalist species at a 1:1 ratio. Regardless of the specialization score, the elements of the *C* matrix were taken such that the total consumption ability of each species is similar but not identical (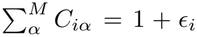, where *ϵ*_*i*_ ~ *Normal*(μ = 0, *σ* = 0.2)). In this way we avoided unrealistic coexistence due to identical fitness values. *ϵ*_*i*_ ~ *Normal*(*μ* = 0, *σ* = 0.2)). In this way we avoided unrealistic coexistence due to identical fitness values.

A second ecological structure was defined through the stoichiometric matrix of resource transformation *P*. Controlling the distribution of its entries, we compared ecosystems where resources are organized in a trophic chain (i.e. nested production), with ecosystems where every resource can be transformed into any other (i.e. random production); And finally, we also simulated communities where all consumed resources are transformed into biomass (i.e. no cross-feeding). Nested production was ensured by sampling the *P* entries below the diagonal with probability = 1 and 0 otherwise. Instead, for random production, we sampled the *P* entries below and above the diagonal with equal probability 0.5, and maintained the same sparsity as for the nested case. In both scenarios, the diagonal elements *Pii* are set to 0 and the transformation potential of each resource *β* is set equal to 1 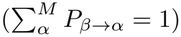 to ensure energy conservation. The no cross-feeding case was modeled by setting the leakage fraction *l*_*iα*_ = 0, so that all resources are transformed into biomass.

The last ecological structure was defined through the externally provided resources. In particular, while we assumed that the total number of possible resources (*M*) is equal to 80, we only provided a subset (*m* = 8, 16, 32, 64). Regardless of the number of provided resource types, the total supply was kept constant (*R*_*0α*_ = *K/m*, with *K* = 320) to control for biomass.

Across the different structure types, the following parameters were conserved: The leakage fraction was assumed species- and resource-specific, and its values were drawn from a uniform distribution between 0 and 1 (*l*_*iα*_ ~ *Unif*(0, 1)); The resource values (*w*_*α*_) were also drawn from the same uniform distribution, and then normalized by *M*, so that on average *w*_*α*_ = 1*/M*; finally the basal dilution rate was *d* = 1.

With these parameters, we simulated a total of 48 ecological structure conditions (4 consumption strategies x 3 production strategies x 4 environmental supplies). For each of them, we sampled an increasing number of species ranging from 10 to 300 (with intervals of 10 until 100, then intervals of 20 until 200 and of 50 until 300). Replicating this procedure 20 times, gave us a total of 16320 independently simulated communities. We seeded all sampled species with equal densities, then ran the dynamics for 2500 time steps, which was enough to reach steady state, and counted the surviving species with abundance *N*_*i*_ *>* 10^−^6. All simulations were run via Python scripts [version XXX, REF].

#### Disturbance simulations

We modeled three types of disturbances independently. The first type consisted of increasing the basal dilution rate (*d* = 1) by 0, 1, 2, …, 10; The second consisted of a species-specific death term (*ϵ*_*i*_), which we refer to it as the antibiotic-like disturbance, but could represent exposure to other toxins or higher temperatures. In particular, we sampled *ϵ*_*i*_ from a normal distribution of mean *μ* = 1, 2, …, 10 and standard deviation *σ* = 1, 2, …, 10 respectively, mimicking variation in the species’ susceptibility. Finally, the third disturbance type consisted of the removal of 0 to 100% of the provided resource types, causing both a loss in the resource diversity and total concentrations.

We simulated these disturbances on a subset of the previously generated communities: those that were assembled by sampling 100, 200 or 300 species, in environments with 16, 32 or 64 resource types. We removed the condition with 8 provided resources given the low number of coexisting species. For each community we retrieved the steady state abundances and applied the 3 types of disturbances with different intensities for additional 2500 time points.

### Statistics

To evaluate the effect of ecological structures on richness first, and robustness later, we performed multiple linear regression analysis using the *R* function *lm* [REF]. For richness *Y*, we first used the formula *Y* ~ *specialization* + *nestedness* + *m* + *S*, where *m* indicates the number of provided resources and *S* the number of sampled species; specialization takes values 1, 0.8 and 0.5, while nestedness takes values 0 or 1. For this test, we excluded communities without cross-feeding because these do not have a specific nestedness value. To quantify the effect of cross-feeding, we create a new variable *cf* with values 0 (when production is absent) or 1 (when production is either nested or random). Then we used the formula *Y* ~ *specialization* + *cf* + *m* + *S*. To quantify the relative contribution of each variable, we used the *lm*.*beta* package [REF], which standardizes the coefficients of the previously obtained *lm* models.

To test the effects on robustness, we repeated the same procedure but this time the dependent variable *Y* is the rate of either absolute or relative species loss.

### Mapping to pairwise interactions

To transform the resource-mediated interactions into direct species-species interactions, we used a recently developed framework mapping environment-organism dynamics (like ours) into Lotka-Volterra dynamics [24]. Given a general formulation of species and resource dynamics:

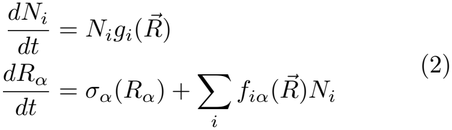

where 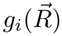 denotes the sensitivity function describing the per-capita growth rate of species *i* in a particular environment 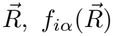 denotes the impact function describing the rate at which one unit of *α* modifies its chemical environment through species *i*, and *σ* denotes the flows of intermediates into or out of the system.

Following this formulation, the impact of a species *j* on a second species *i* can be described by 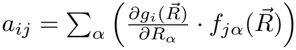. In other words, for each resource *α*, this accounts for the effect of *j* on *α* and how much such change affects the growth rate of *i*. The intrinsic growth rate of species *i* is given by 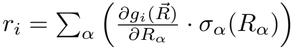.

In our formulation (eq. 1):

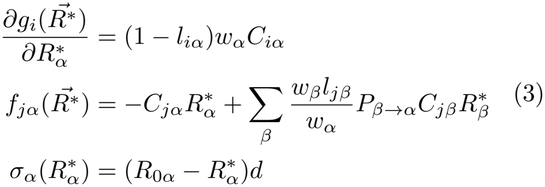

where impact and sensitivity functions are evaluated at steady state (*R*^∗^). Thus, we calculate the interactions and the intrinsic growth rate as follows:

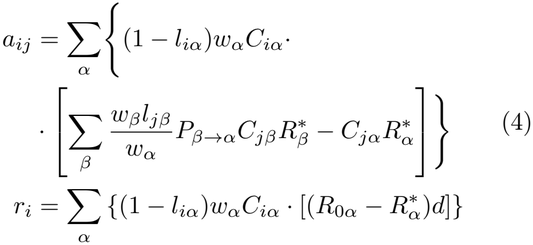

Notice that these quantities represent the equivalent of the Lotka-Volterra interaction and intrinsic growth rate terms, but they are calculated at the resource steady-state [24].

Finally, for each community we normalized the interaction terms of each species by the self-interaction term 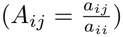.

## Data availability

Data and scripts will be made publicly available upon publication.

## Acknowledgments

We thank all the members of the Mitri and Pacheco groups at the University of Lausanne for fruitful discussions throughout the project.

M.A., C. V. and S.M. were funded by the Swiss NSF Eccellenza Grant PCEGP3_181272, project grant 236360 and the NCCR Microbiomes SNF 51NF40_180575.

## Authors contribution

M.A. Co-designed and co-supervised the study, produced and analyzed simulation data, and wrote the first version of the manuscript; A.R.C. Wrote the scripts for the simulations, produced and analyzed simulation data and reviewed the manuscript; C.V. Co-designed and co-supervised the study and reviewed the manuscript; S.M. Co-supervised the study, edited the manuscript and acquired funding.

## Supplementary materials

**Fig. S1:**
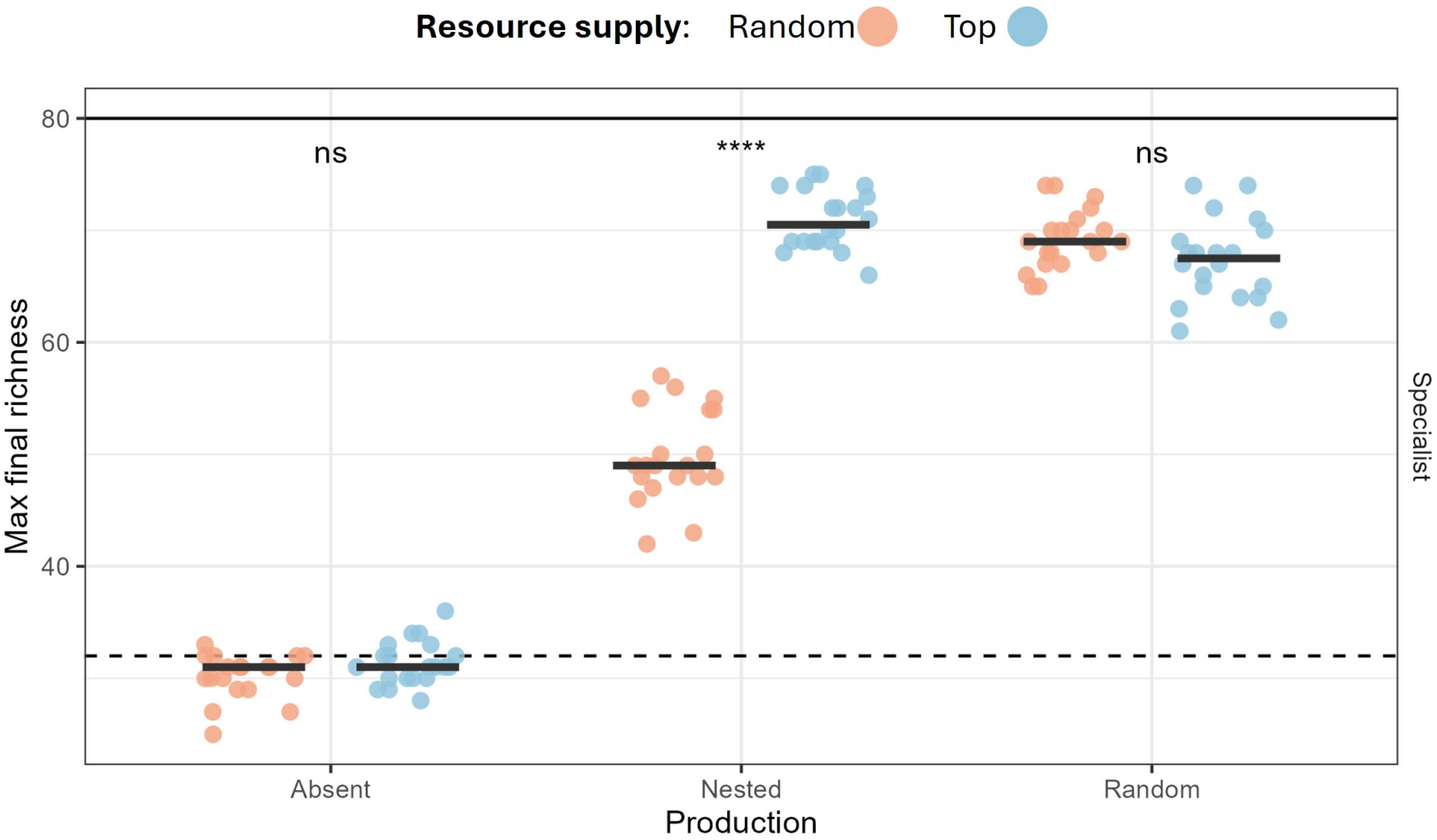
The effect of nested production on richness. Here, we compare the number of surviving species across different types of production (absent, nested or random) and between 2 different resource supply strategies: Random resource supply consists of providing *m* resource types randomly sampled out of the total *M*. Here, *m* = 32 and *M* = 80. Instead, *Top* resource supply consists of providing the first *m* resources. Being the first resource types means that the species with nested production can produce any other resource type. Dashed and solid black lines represent respectively the limits imposed by the provided (*m* = 32) and the total resources (*M* = 80). Black segments represent the median of the data points and the asterisks indicate the significance level (∗ ∗ ∗∗ for p-value*<* 10^−4^)

**Fig. S2:**
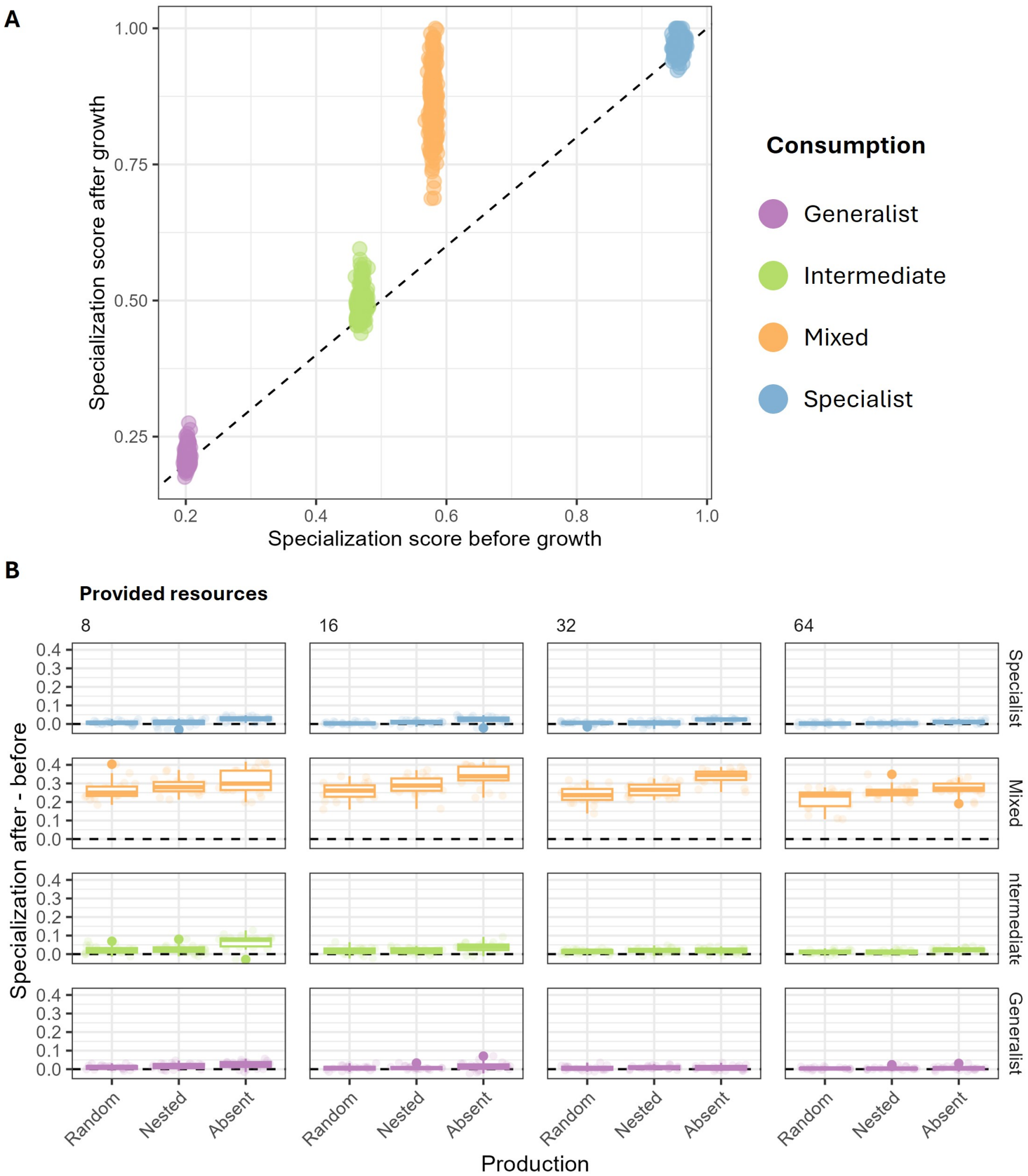
Change in specialization after selection. **A)** Community specialization score before and after stabilization. **B)** Change in specialization score across conditions. The specialization score was computed as the average of the specialization scores of all species composing the community. For each species *i*, the specialization score *s*_*i*_ is computed from the entropy of its resource utilization: 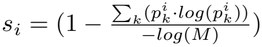, where 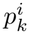 is the normalized consumption of resource *k* by species *i*. For a specialist species 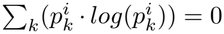, while for a species that consumes all resources equally 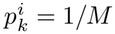 and 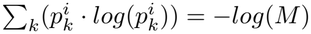.

**Fig. S3:**
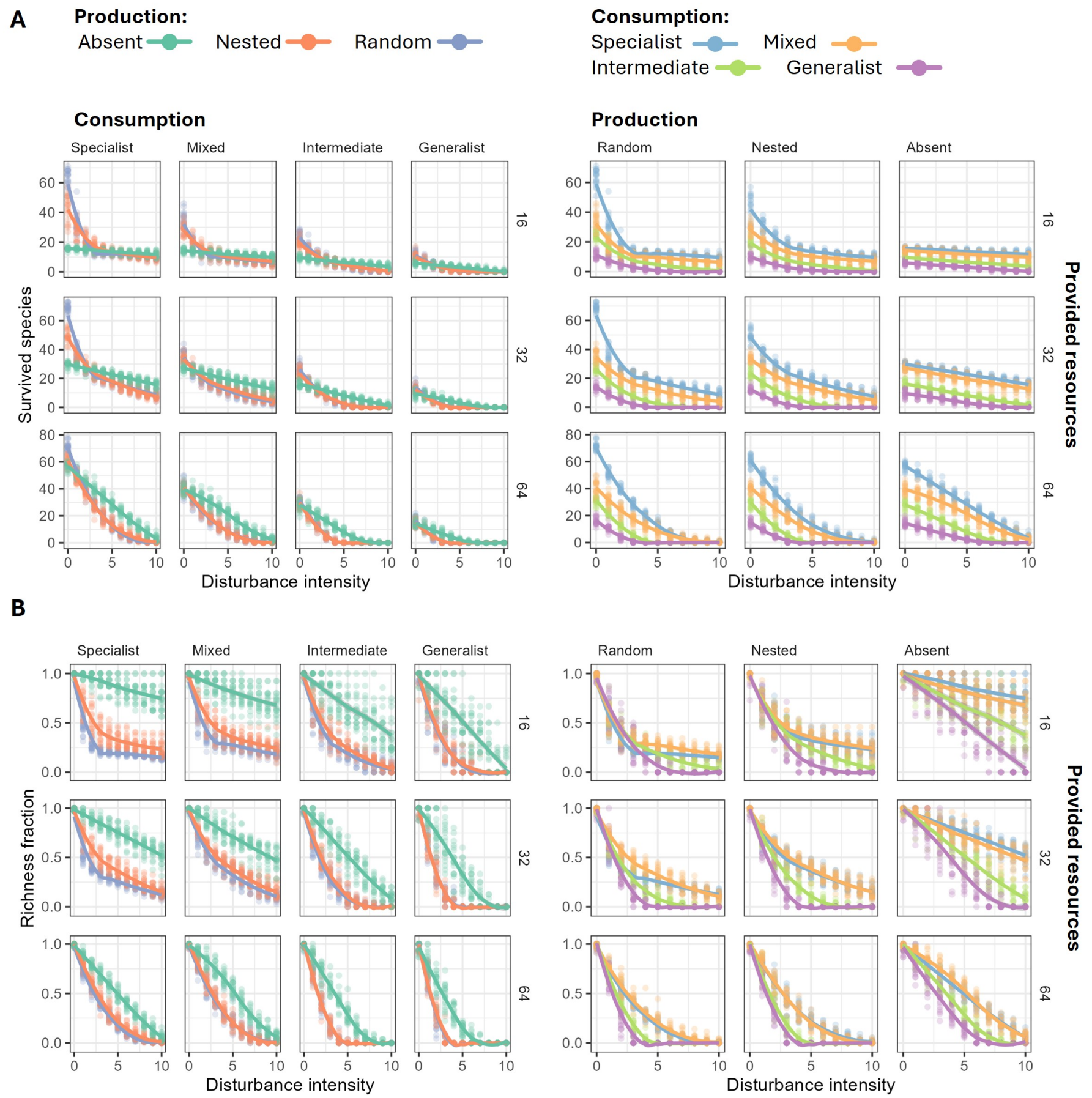
Species loss across conditions. **A-B)** Absolute or relative species loss upon disturbance. The panels on the left show the data organized by consumption, while the panels on the right show the same data, but organized by production types. Individual dots correspond to independent communities, while the continuous colored lines represent their group-specific smoothed averages.

**Fig. S4:**
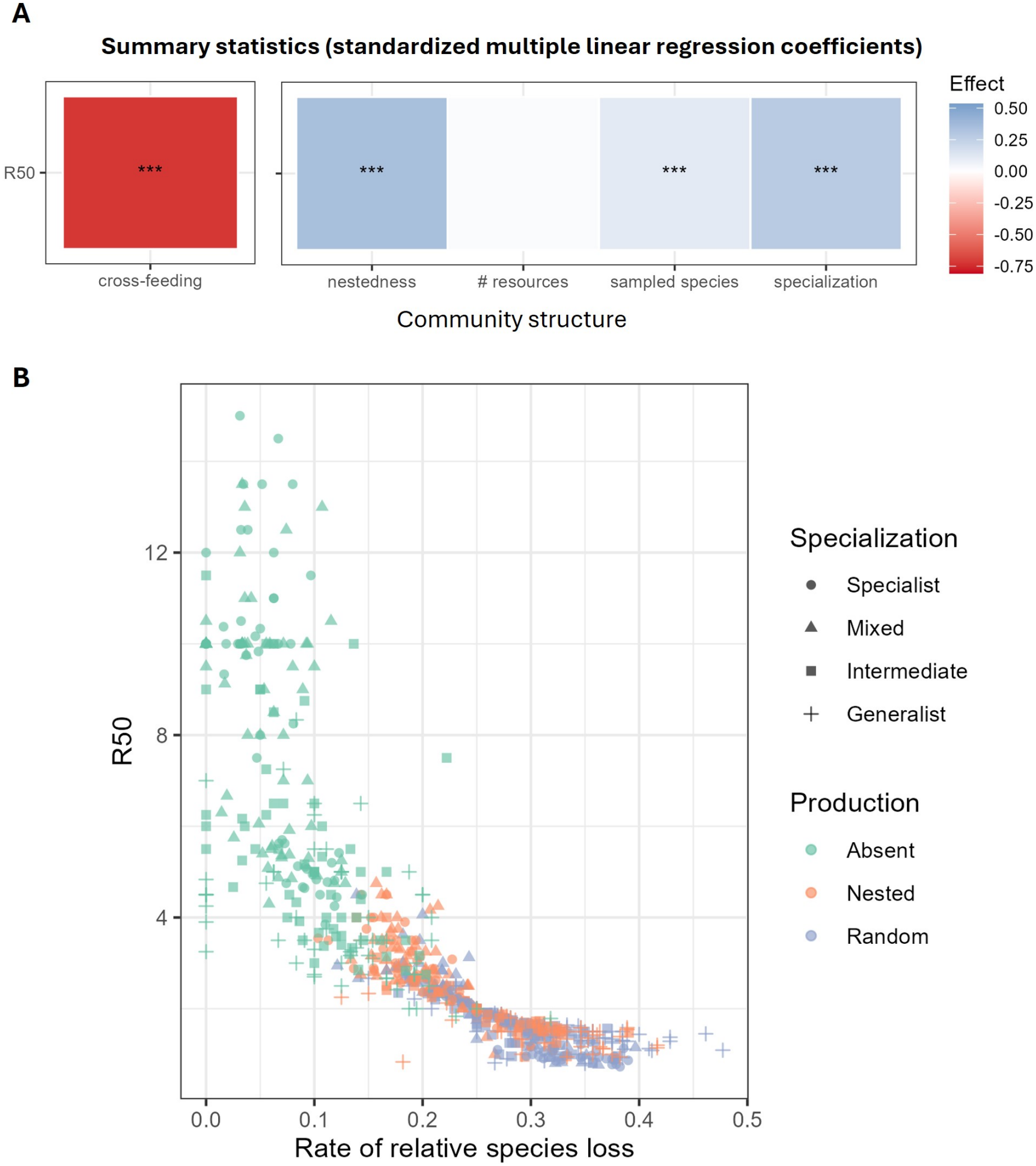
Ecological structure and R50. **A)** Standardized multiple linear regression coefficients whereby the independent variables are nestedness, sample size, provided resources, cross-feeding and specialization, and the dependent variable is the *R*50 measure of robustness. This is defined as the amount of disturbance needed to lose at least 50% of the initial richness (see Materials and Methods). Asterisks indicate p-values *<* 10^−3^. **B)** Relation between *R*50 and rate of relative Species loss across conditions.

**Fig. S5:**
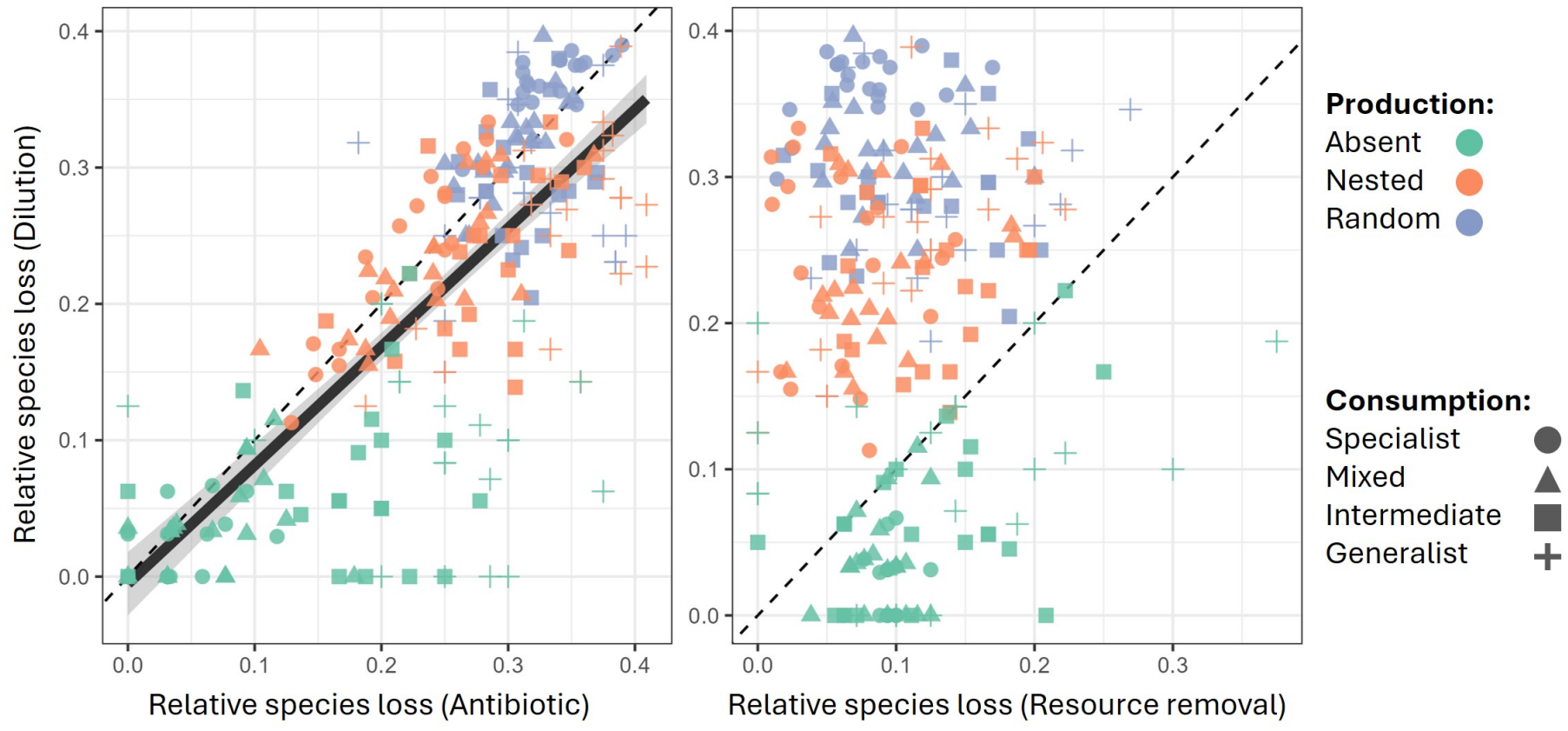
Robustness across disturbance types. Here we test whether robustness (measured as the rate of relative species loss) is conserved across disturbance types. We show how robustness to dilution correlates with antibiotic-like disturbance (slope = 0.87, *p-value<* 10^−16^), but does not correlate with resource removal (slope = 0.09, *p-value*=0.516, fit not shown). The diagonal dashed line is to facilitate the 1 to 1 comparison.

**Fig. S6:**
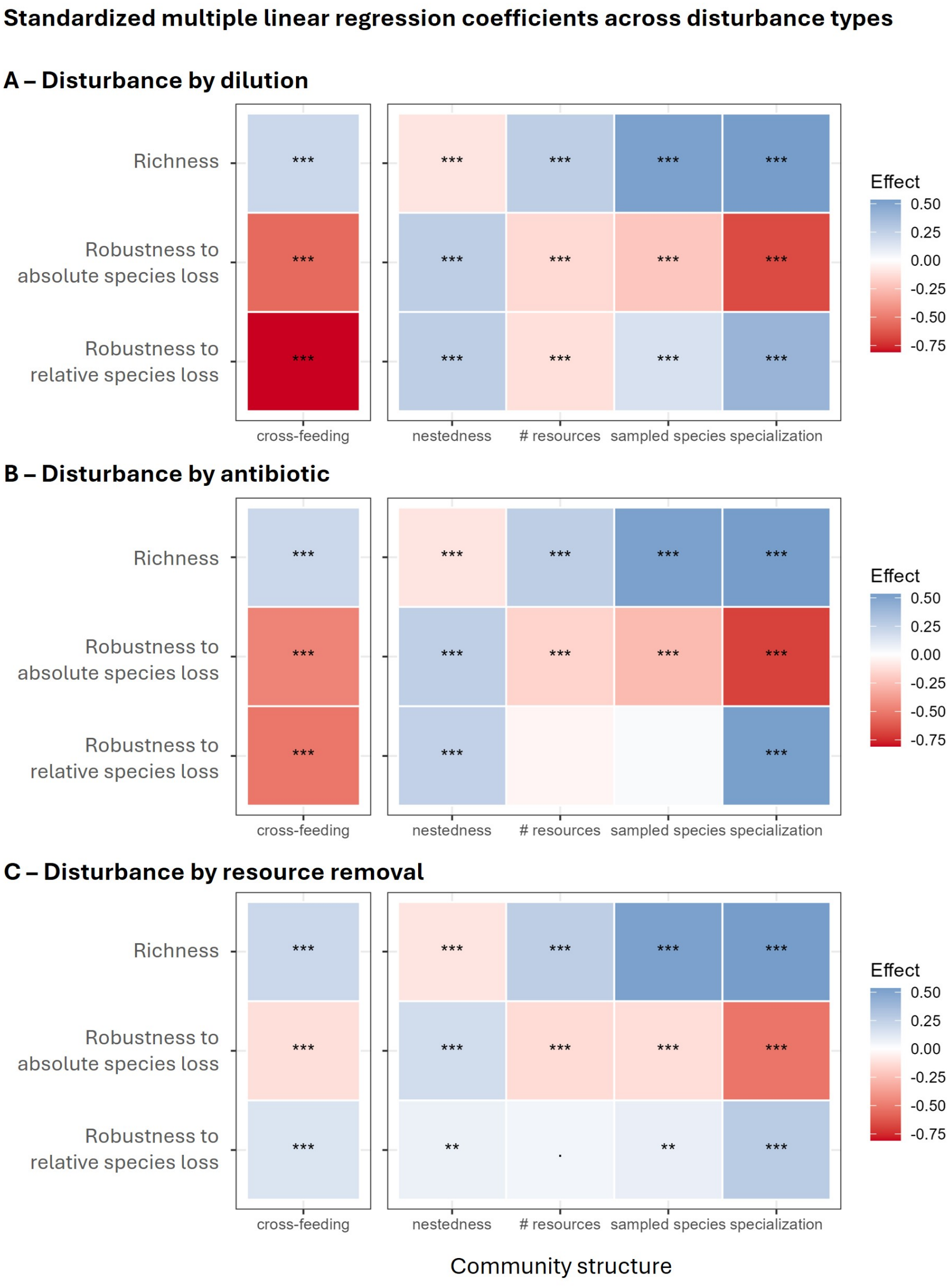
Structure effects across disturbance types. **A-C)** Standardized multiple linear regression coefficients (“Effect” represented by color) for dilution, antibiotic-like and resource removal, respectively. Here, the independent variables are nestedness, provided resources, sample size, specialization and cross-feeding, and the dependent variables are richness or robustness to either absolute or relative species loss. Cross-feeding is separated from the rest because its effects were tested independently (see *Materials and Methods*). The 3 asterisks indicate p-values *<* 10^−3^.

**Fig. S7:**
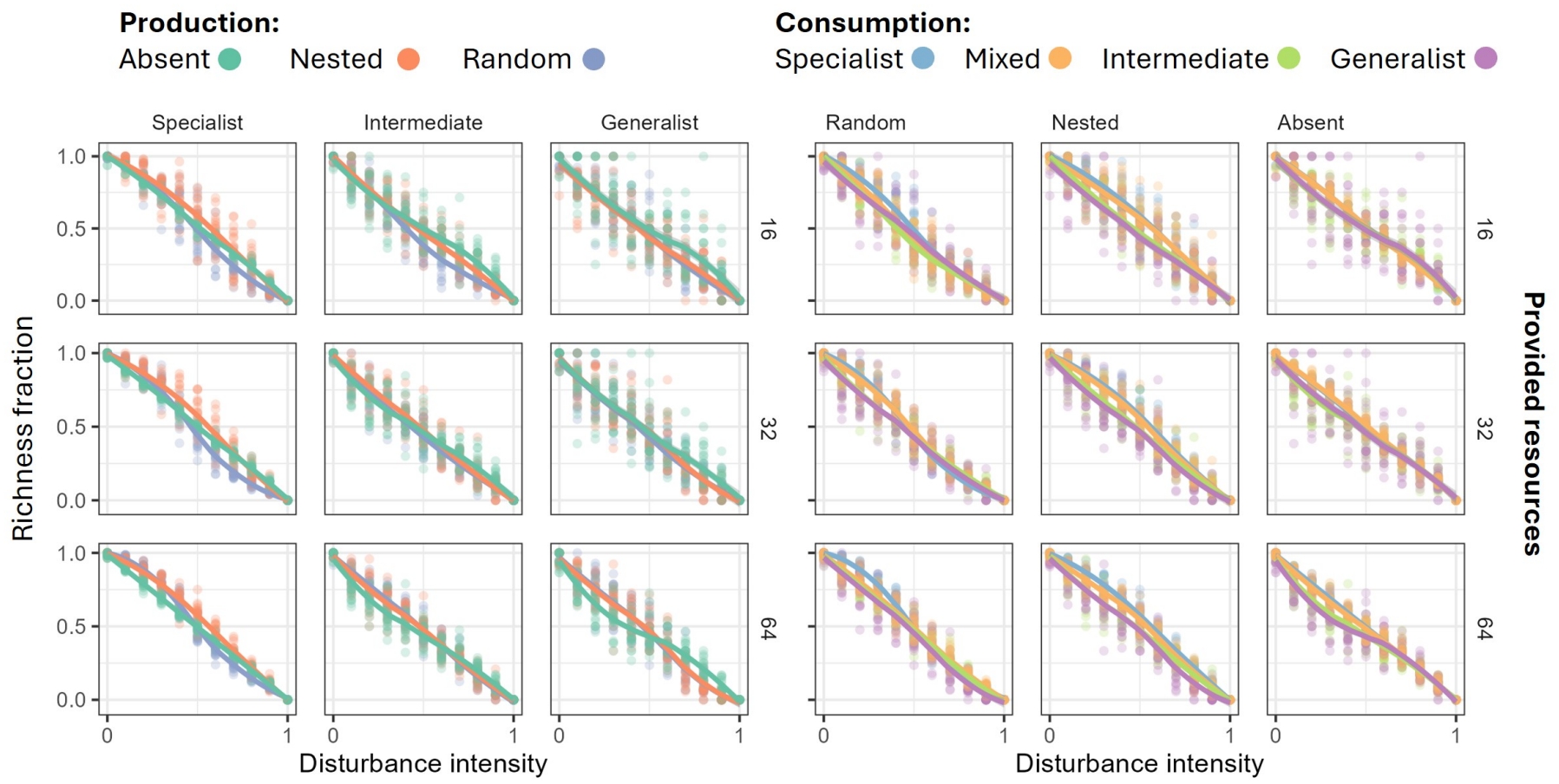
Robustness to resource removal. Relative species loss upon disturbance (normalized by the initial richness). Here, disturbance intensity goes from 0 (no resource removed) to 1 (all resource types removed). Individual dots correspond to independent communities, while the continuous colored lines represent per-group smoothed averages. The two panels show the same data, but color-coded based on their production (left) or consumption types (right).

**Fig. S8:**
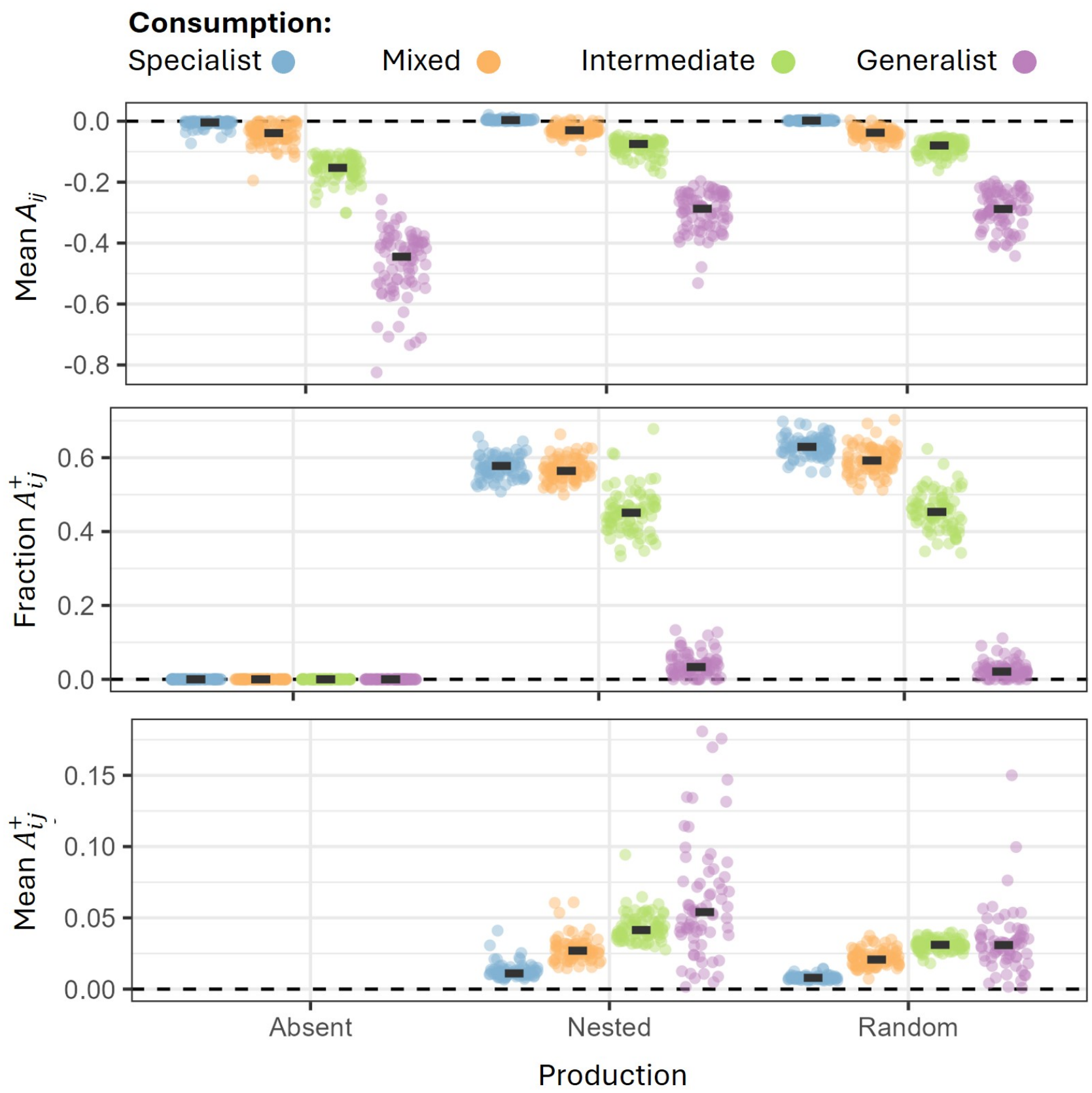
Pairwise interactions across ecological structures. Here, we show some properties of the pairwise interaction distributions obtained across the simulated conditions. The first row represents the mean of all interactions observed within a community, the second row shows what fraction of these are positive interactions, and the third row the mean of these positive interactions. Overall, generalist communities have stronger negative interactions, and fewer but stronger positive. All interaction terms are normalized by the species-specific intra-specific interaction term (see *Materials and Methods*).

**Fig. S9:**
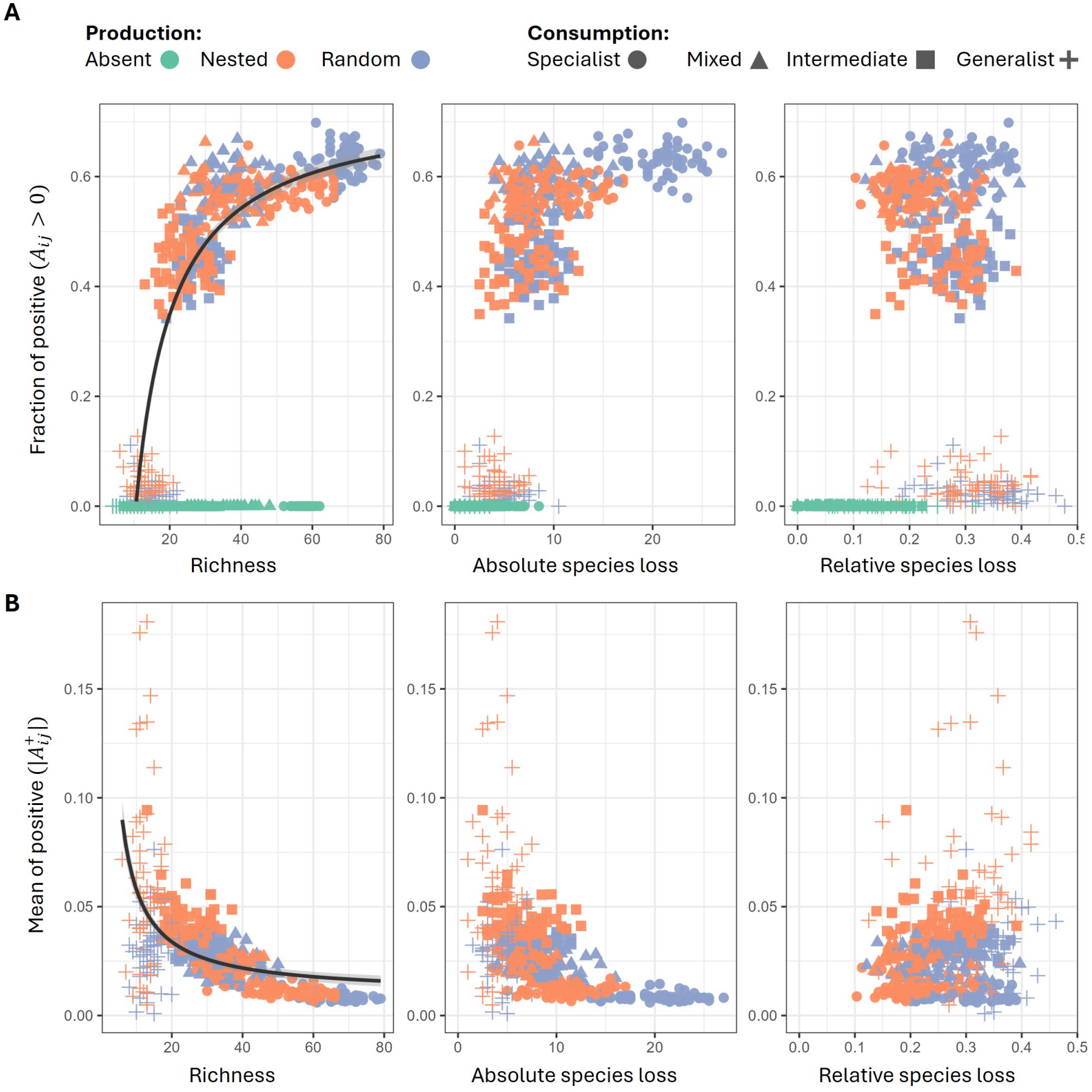
Positive interactions, richness and robustness. **A-B)** Richness and robustness (measured either as the rate of absolute or relative species loss) in relation to the fraction of positive interactions (A) or the mean of such positive interactions (B). While we can identify some relationship between richness and interactions parameters, no relationship emerges with the relative species loss.

**Fig. S10:**
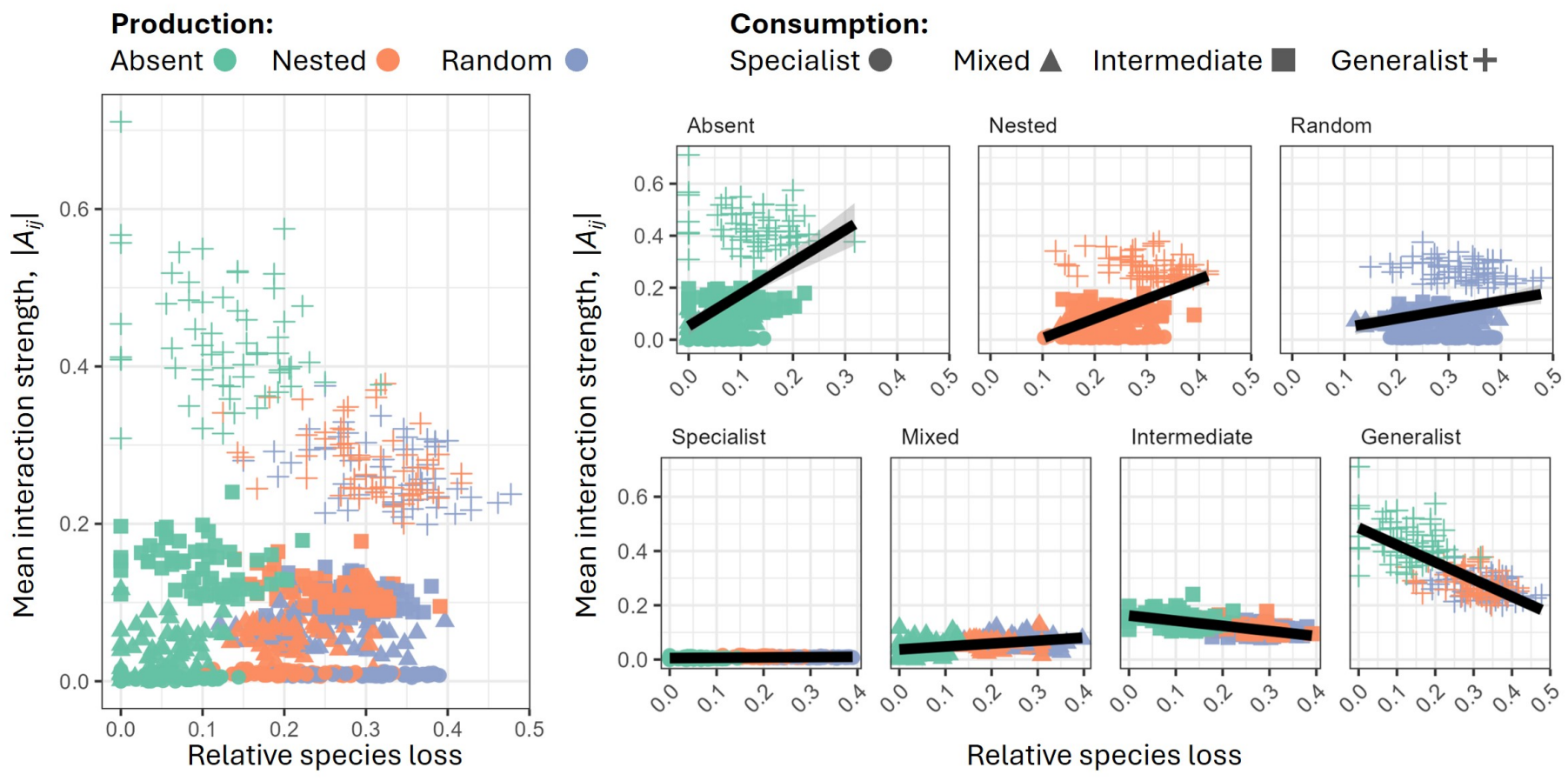
Interaction-robustness relationships depend on underlying structure. Overall we observe no relationship between the rate of relative species loss and the mean interaction strength. When grouping by ecological structures, opposite relationship might emerge, as shown by the linear regression lines.

